# Contrasting morphological responses of mushroom pulp fibers to chitinase and β-1,3-glucanase

**DOI:** 10.64898/2026.12.04.771540

**Authors:** Satomi Tagawa, Yudai Tagawa, Hiroya Nakauchi, Sangho Koh

## Abstract

In fungal cell walls, chitin is thought to occur as a chitin–glucan complex covalently linked to β-1,3-glucan. We treated mushroom pulp, a fibrous material prepared from shiitake (*Lentinula edodes*) and reishi (*Ganoderma lucidum*) fruiting bodies, with chitinase or β-1,3-glucanase and imaged it with fluorescent probes for chitin (calcofluor white and wheat germ agglutinin) and β-1,3-glucan (aniline blue fluorochrome). Chitinase lowered the field-wide chitin signals to 0.13–0.22 of the control, whereas the β-1,3-glucan signal was not significantly reduced; the β-1,3-glucanase showed the opposite pattern in both species. Image analysis showed that the fibers kept their shape after chitinase treatment, whereas β-1,3-glucanase treatment made them thinner and more kinked, clearly in reishi and to a lesser extent in shiitake. These results suggest that, in mushroom pulp, fiber shape is maintained mainly by β-1,3-glucan, within which chitin is held.

---

The main industrial source of chitin is crustacean shells, but fungi such as mushrooms are attracting attention as a chitin source that is not of animal origin, contains no allergenic proteins, and is available throughout the year^1)^. However, fungal chitin does not occur alone; it forms the inner layer of the cell wall as an alkali-insoluble chitin–glucan complex covalently linked to branched β-1,3-glucan^2,3)^. Indeed, chitin nanofibers isolated from mushroom fruiting bodies have a lower nitrogen content than crustacean chitin, which has been explained by the presence of a complex with β-glucan^4)^, and chitin nanofibers obtained from button mushrooms (*Agaricus bisporus*) retained 50–65% glucan^5)^. In other words, “chitin” obtained from fungi is in practice often a complex of chitin and β-glucan. It is therefore important for its use to understand the respective roles of chitin and β-1,3-glucan. We have developed “mushroom pulp,” in which mushroom fruiting bodies are treated with alkali and bleached at room temperature and atmospheric pressure, and then defibrated in a commercial blender to give an aqueous fiber slurry^6)^ (Japanese Patent Application No. 2023-113715). Mushroom pulp is considered to consist mainly of alkali-insoluble chitin and β-1,3-glucan, with proteins, pigments, and cell contents removed. Because the components that covered the cell-wall polysaccharides have been removed, fluorescent probes and enzymes reach these polysaccharides more easily than in raw fruiting bodies. In this study, we therefore treated mushroom pulp separately with chitinase and β-1,3-glucanase, evaluated each polysaccharide qualitatively with fluorescent probes, and examined the fiber shape by image analysis to investigate the roles of chitin and β-1,3-glucan in the pulp. We used two mushrooms with contrasting properties. Shiitake (*Lentinula edodes*) is a soft edible mushroom that accounts for about one-fifth of the world’s cultivated mushroom production^7)^, and thinned-out and off-grade fruiting bodies are readily generated during its production. Reishi (*Ganoderma lucidum*) is a hard mushroom that is generally not eaten as is; its extracts and powders are used as dietary supplements and in traditional herbal medicine, and its cultured mycelium is one of the species most frequently used for mycelium-based materials^8)^.

Whole fruiting bodies of shiitake and reishi were treated with 2% NaOH and then bleached with 30% hydrogen peroxide under UV irradiation (both at room temperature and atmospheric pressure) according to our previous method^6)^, washed with water, and then defibrated in a commercial blender to obtain a mushroom pulp slurry. The slurry was used as a 1 wt% aqueous dispersion. For each species, the pulp dispersion was mixed with 50 mM sodium acetate buffer (pH 5.4) and divided into tubes, and enzyme was added to give 1000 µL of reaction mixture (3 mg solids, 0.3 wt%; final buffer concentration approx. 34 mM). The enzymes were an endo-type chitinase (EC 3.2.1.14, CTN-50-01) and a β-1,3-glucanase (β-1,3-Glucanase B, TGL-75-01) (both from Thermostable Enzyme Laboratory Co., Ltd.). This β-1,3-glucanase was chosen because, according to the manufacturer’s data, it also hydrolyzes insoluble yeast β-glucan at about 80% of its activity toward laminarin. The amounts added are given in Table 1. Because the chitinase unit is defined with *p*-nitrophenyl chitobioside and the β-1,3-glucanase unit with laminarin, the extent of degradation is not compared between the two enzymes. Buffer alone was added to the control. Reactions were carried out in sealed tubes at 85 °C for 3 h, with inversion mixing every hour. After the reaction, the tubes were photographed side by side before washing. In the main experiment, one tube was used for each condition.

**Table 1.** Conditions of enzyme treatment.

| Condition | Enzyme | Amount added | Activity per mg of solids | Protein |
|---|---|---|---|---|
| Control | None (buffer only) | — | — | — |
| Chitinase | Endo-type chitinase (CTN-50-01) | 30 µL | 0.83 U<sup>a</sup> | 42 µg |
| β-1,3-Glucanase | β-1,3-Glucanase B (TGL-75-01) | 24 µL | 12.2 U<sup>b</sup> | 58 µg |

Reaction mixture 1000 µL (3 mg pulp solids, sodium acetate buffer pH 5.4, final concentration approx. 34 mM), 85 °C, 3 h. ^a^ Unit defined with *p*-nitrophenyl chitobioside as the substrate. ^b^ Unit defined with laminarin as the substrate.

Each reaction mixture was resuspended and divided into three portions, each stained with a single dye. For calcofluor white (CFW) and aniline blue fluorochrome (ABF), the buffer was exchanged with 0.05 M potassium phosphate (pH 8.6; twice for ABF), and samples were stained for 10 min at room temperature in the dark with Calcofluor White Stain (Sigma-Aldrich; final concentration 0.001% as Calcofluor White M2R) or the purified fluorochrome sirofluor (Aniline Blue Fluorochrome, Biosupplies; final concentration 0.01%). For wheat germ agglutinin (WGA), samples were exchanged into phosphate buffer (pH 7.4), blocked with 0.2 wt% gelatin, and stained with rhodamine-labeled WGA (Vector Laboratories, RL-1022, 1:500 dilution). Observations were made with a fluorescence microscope (BX43, Olympus; ×40 objective, NA 0.65) with the U-FUNA (CFW), U-FUW (ABF), and U-FGWA (WGA) filter cubes, and images were captured with a cooled color camera (WRAYCAM-CIX832, Wraymer; 0.0726 µm/px). Exposure time and gain were fixed for each dye so that brightness could be compared between conditions for the same dye. Fields showing aggregated regions, in which fibers overlapped densely and could not be measured individually, were excluded (six fields in the shiitake ABF chitinase condition; Fig. S4). In total, 185 fluorescence images (6–16 fields per species × dye × condition; Table S2) were analyzed.

Image analysis was performed in Python using the camera channel corresponding to each dye (Figs. S1–S3, Table S1). The staining signal of each polysaccharide was evaluated as the mean intensity of the whole field after subtracting the background brightness, which was estimated as the minimum intensity within a 40 µm diameter region, much larger than the fibers (grayscale opening). The whole field, rather than individually detected fibers, was used so that fibers whose signal had dropped were also included. Fiber shape was evaluated along fiber centerlines detected as intensity ridges^9)^ by three indices (Fig. 4a): width (full width at half maximum of the intensity profile across the fiber), kink (change in fiber direction per 2.0 µm along the fiber; local bending), and tortuosity (length along the fiber divided by the straight-line distance between the ends of a 20 µm segment; overall waviness). Because the measured width depends on brightness, widths were converted to those expected at the brightness of the control, and width was not determined when the staining signal fell below one-third of the control. Kink and tortuosity were evaluated in CFW images.

95% confidence intervals were obtained by bootstrapping with the field as the unit. Each treatment was compared with the control by a two-sided Mann–Whitney U test with the field as one sample, and *p* values were adjusted by Holm’s method within each species × probe. Because one reaction was quantified per condition, these analyses show whether differences are large relative to the field-to-field variation within a sample. The same trends were confirmed in three independent treatments of both species, including preliminary experiments.

We first compared the suspensions after the reaction and before washing by eye (Fig. 1). After β-1,3-glucanase treatment, cotton-like aggregates formed throughout the suspension, and the liquid between the aggregates appeared clear. This tendency was common to both species and was more pronounced in reishi. After chitinase treatment, the suspension as a whole appeared uniformly white, but film-like aggregated regions that had settled at the bottom of the tube, rather than floating at the surface, were visible to the eye both before and after washing. These regions were not captured in the photographs. No aggregation was observed in the control.

**Fig. 1.**
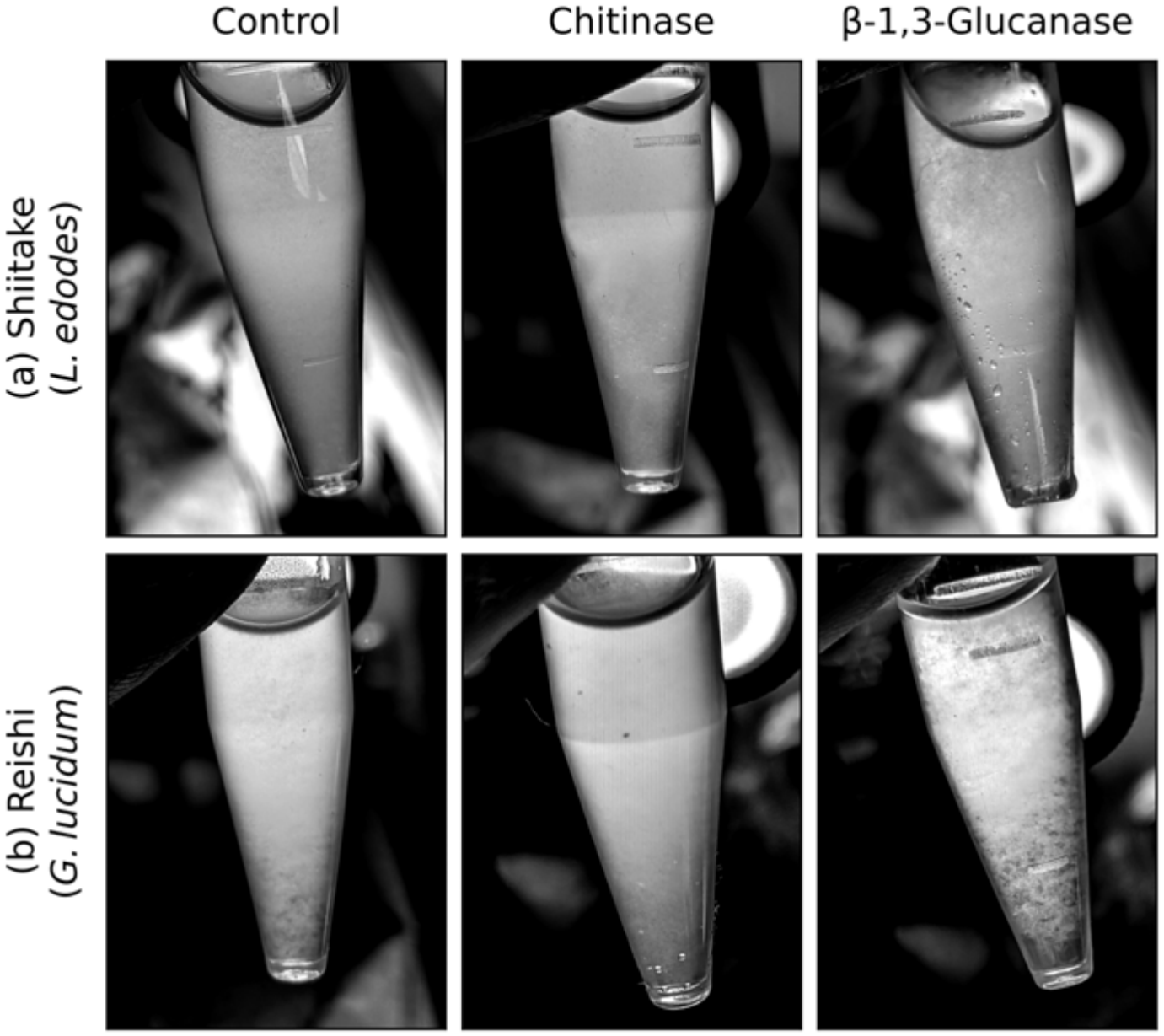
Suspensions after the reaction, before washing. Aggregates are visible throughout the suspension after β-1,3-glucanase treatment. The film-like aggregated regions formed after chitinase treatment are not clearly visible in these photographs. (a) shiitake, (b) reishi.

Representative fluorescence images of each condition are shown in Fig. 2, and the field-wide fluorescence intensities relative to the control are shown in Fig. 3 and Table 2. After chitinase treatment, the signals of both chitin probes decreased markedly in both species (CFW: shiitake 0.22, reishi 0.13; WGA: shiitake 0.17, reishi 0.15; ratio to control). In contrast, when the same reaction mixtures were stained with ABF, the decrease in the β-1,3-glucan signal was small and could not be distinguished from the control in reishi (1.18). In shiitake, the value was somewhat lower (0.59), but the variation among fields was large and the difference from the control was not significant (*p* = 0.19). In both species, the decrease was smaller than that of the two chitin probes (0.13–0.22, all *p* < 0.001). β-1,3-Glucanase treatment showed the opposite pattern: the ABF signal decreased to 0.47 in shiitake and 0.40 in reishi (*p* < 0.05 and *p* < 0.001, respectively), whereas the CFW signal (0.62 and 1.05) was not significantly different from the control. Each enzyme left far more of the signal of the polysaccharide it does not degrade than of its target, so that the two enzymes serve as controls for each other. Each enzyme is therefore considered to have removed mainly its target polysaccharide, and this result was common to both species.

**Table 2.** Field-wide fluorescence intensity (ratio to control)

| Species | Probe | Chitinase | β-1,3-Glucanase |
|---|---|---|---|
| Shiitake | CFW | 0.22*** (0.15–0.41) | 0.62 (0.43–1.12) |
| Shiitake | WGA | 0.17*** (0.13–0.23) | 0.77 (0.60–1.21) |
| Shiitake | ABF | 0.59 (0.37–1.00) | 0.47* (0.29–0.75) |
| Reishi | CFW | 0.13*** (0.09–0.21) | 1.05 (0.66–1.72) |
| Reishi | WGA | 0.15*** (0.06–0.28) | 0.72 (0.32–1.40) |
| Reishi | ABF | 1.18 (0.49–2.14) | 0.40*** (0.15–0.61) |

**Fig. 2.**
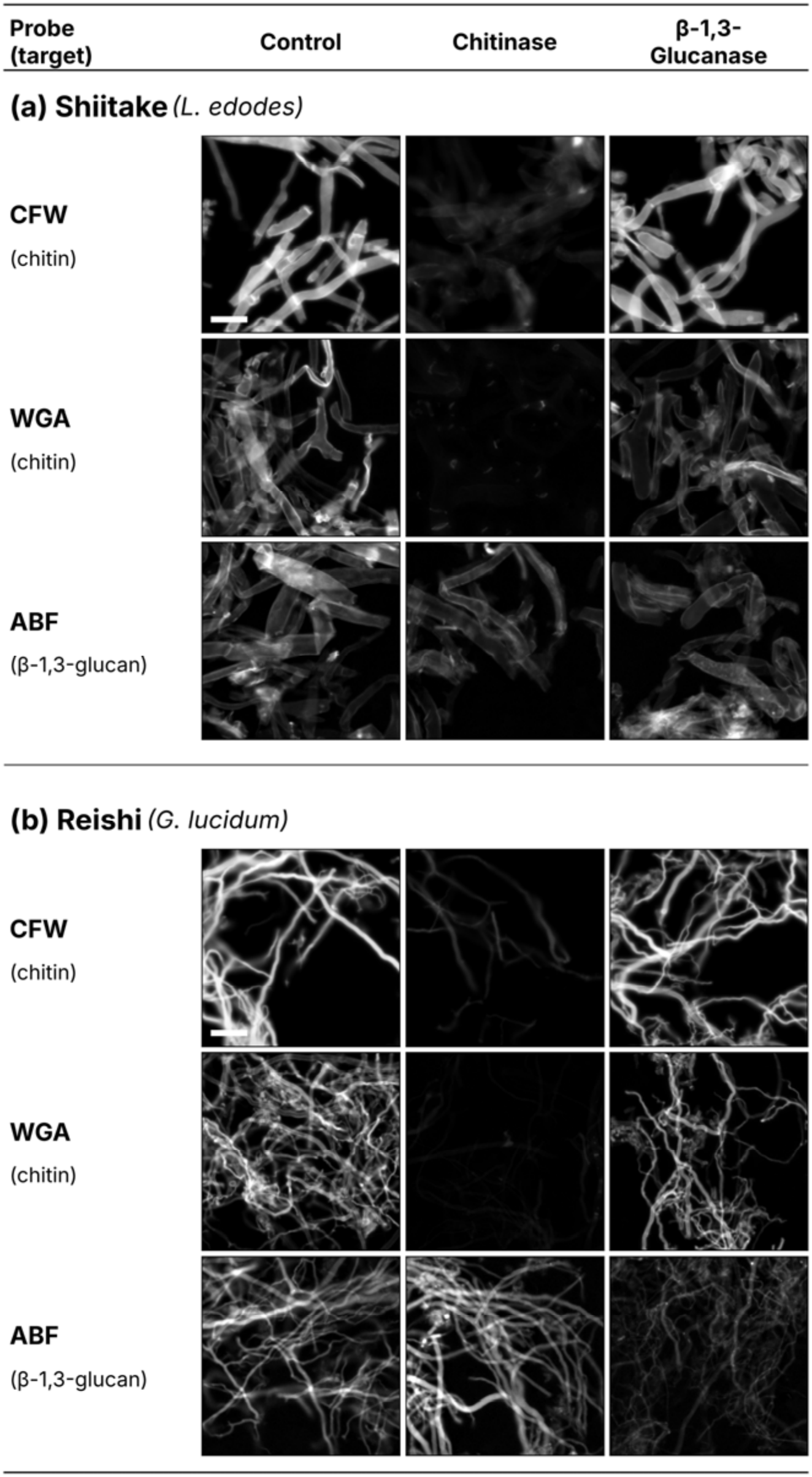
Fluorescence images of enzyme-treated mushroom pulp. Fields showing aggregated regions were excluded, and fields in which hyphae are spread across the field of view are shown; quantitative comparisons are given in Figs. 3 and 4. Rows are probes(CFW, WGA: chitin; ABF: β-1,3-glucan) and columns are treatments. Images in the same row are shown with the same display range. (a) shiitake, (b) reishi. Scale bar: 20 µm.

**Fig. 3.**
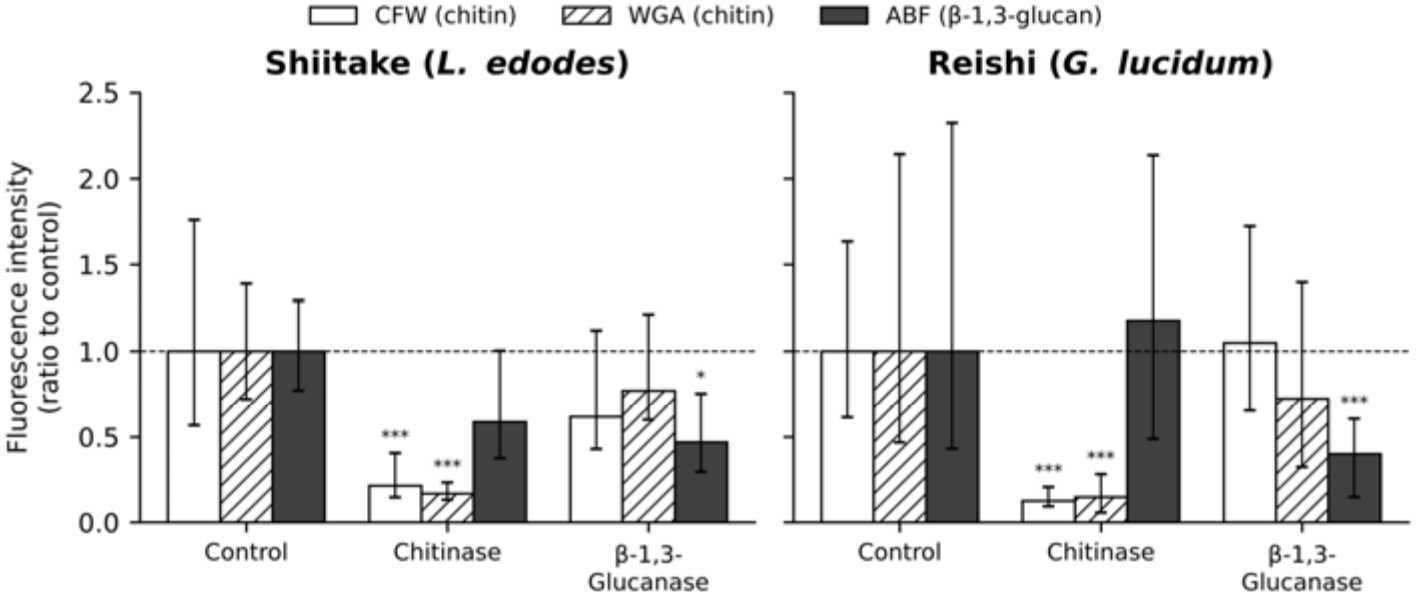
Field-wide fluorescence intensity relative to the control. Error bars are 95% confidence intervals obtained by bootstrapping with the field as the unit. The dashed line indicates the control (1.0). Comparison with the control: \**p* < 0.05, \*\*\**p* < 0.001 (Mann–Whitney U test with the field as one sample, Holm-adjusted). Conditions without a symbol are not significantly different. Chitinase mainly lowered CFW and WGA, and the β-1,3-glucanase mainly lowered ABF.

Values are the median of fields relative to the control; 95% confidence intervals obtained by bootstrapping with the field as the unit are given in parentheses. 6–16 fields per group. Comparison with the control: \**p* < 0.05, \*\*\**p* < 0.001 (Mann–Whitney U test with the field as one sample, Holm-adjusted); conditions without a symbol are not significantly different. Fields showing aggregated regions (six fields in the shiitake ABF chitinase condition) were excluded. Because exposure conditions differ among probes, values are not compared between probes.

CFW binds not only chitin but also polysaccharides with β-1,4 or β-1,3 linkages^10)^, whereas ABF binds strongly to β-1,3-glucan^11)^. In this experiment, the ABF signal decreased markedly after β-1,3-glucanase treatment and did not decrease significantly after chitinase treatment; we therefore concluded that the ABF signal in these samples derives mainly from β-1,3-glucan. Similarly, in reishi, chitinase treatment lowered CFW (0.13) by almost as much as WGA (0.15), and no CFW signal remained even though β-1,3-glucan was retained. The CFW signal in mushroom pulp can therefore be interpreted as deriving almost entirely from chitin.

Fiber shape was evaluated by three indices: width, kink, and tortuosity (Fig. 4a). Fibers (hyphae) after β-1,3-glucanase treatment were thinner and more bent than the control (Fig. 4b–e). When the chitin remaining in the fibers was observed with CFW, the width after β-1,3-glucanase treatment decreased significantly in both species. In reishi, the width in WGA and ABF images also decreased significantly. Kink and tortuosity increased significantly in both species. In contrast, fibers after chitinase treatment retained their shape when the remaining β-1,3-glucan was observed with ABF: the width did not differ from the control in shiitake and was slightly larger in reishi. Because the CFW and WGA signals fell below one-third of the control, width after chitinase treatment was not determined.

**Fig. 4.**
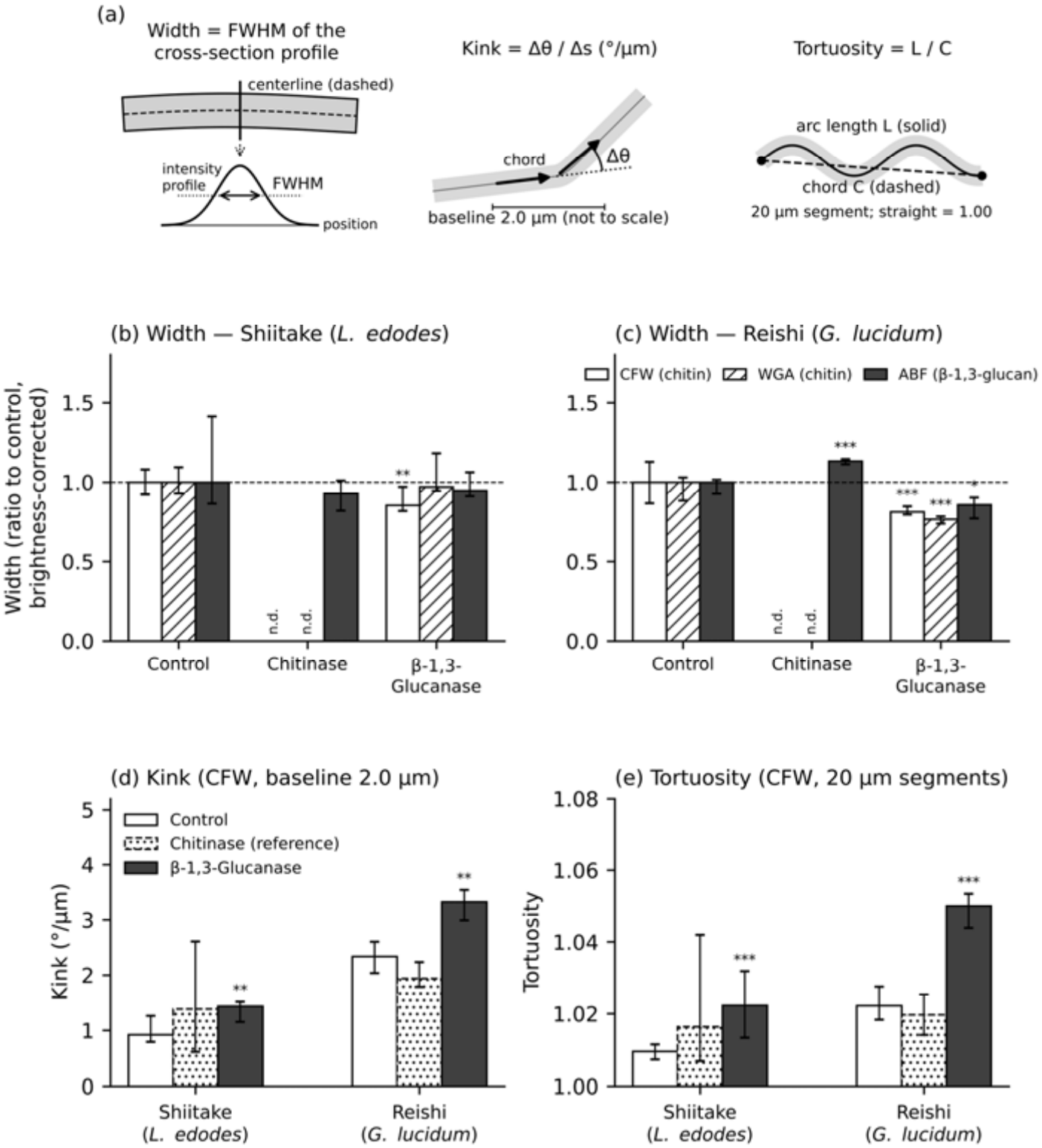
Fiber shape determined by image analysis. (a) Schematic of the three indices. Width is the length over which the brightness exceeds half of its peak in the intensity profile perpendicular to the centerline (full width at half maximum); kink is the change in direction while moving 2.0 µm along the centerline (Δθ/Δs); tortuosity is the length along the fiber L divided by the straight-line distance between its ends C over a 20 µm segment (L/C). (b, c) Brightness-corrected width relative to the control for (b) shiitake and (c) reishi. n.d., not determined because the staining signal was below one-third of the control. (d) Kink and (e) tortuosity in CFW images. The chitinase condition is shown as a reference value (dotted frame), because the CFW signal was weak and only the remaining bright parts were measured. Error bars are 95% confidence intervals. Comparison with the control: \**p* < 0.05, \*\**p* < 0.01, \*\*\**p* < 0.001 (Mann–Whitney U test with the field as one sample, Holm-adjusted). Conditions without a symbol are not significantly different. n.d. conditions and kink and tortuosity of the chitinase condition were not tested.

These results indicate that, in mushroom pulp, it is mainly β-1,3-glucan that maintains the fiber shape. The fibers kept their shape even when the chitin signal fell to about 20% of the control, whereas reducing β-1,3-glucan made the fibers thinner and more easily bent. As noted in the Introduction, in fungal cell walls, chitin is considered to be covalently linked to β-1,3-glucan^2,3)^. Although we did not examine whether this linkage is retained in the pulp, the fiber shape would be maintained as long as the continuous framework formed by β-1,3-glucan remains, even if the chitin chains are cleaved by chitinase. By analogy with fiber-reinforced plastics, β-1,3-glucan corresponds to the resin (matrix) that holds the whole together, and chitin to a filler embedded in it. Removing the filler leaves the shape intact as long as the resin remains continuous, whereas removing the resin causes the shape to be lost. At least in the pulp state, chitin and β-1,3-glucan are considered to be in such a relationship. In our X-ray diffraction study of mushroom pulps, no reflection from α-chitin crystals was detected in reishi, and the order appearing in the diffraction pattern arose from the lateral packing of β-1,3-glucan triple helices^12)^, whereas small chitin crystals were detected in shiitake^12)^. In the present study, in both of these species, which differ in chitin crystallinity, the fibers kept their shape after chitinase treatment and changed shape after β-1,3-glucanase treatment. The slight increase in ABF width in reishi after chitinase treatment is also consistent with a loosening of the β-1,3-glucan layer after chitin removal. Chitin has been regarded as the mechanical skeleton of the fungal cell wall^13)^, but recent solid-state NMR studies have shown that chitin and other glucans jointly form the rigid portion of the cell wall^3,14)^. However, mushroom pulp has been treated with alkali and bleach and is not the same as the living cell wall. In addition, we observed only the shape in water and did not measure mechanical strength. Because 10–20% of the chitin signal remained after chitinase treatment, we cannot exclude the possibility that the remaining chitin supports the fiber shape.

The manner of aggregation also differed between treatments: cotton-like aggregates formed after β-1,3-glucanase treatment, whereas film-like aggregated regions formed after chitinase treatment. After β-1,3-glucanase treatment, fibers that had lost outer β-1,3-glucan and become thinner may have clumped together. After chitinase treatment, fibers whose β-1,3-glucan layer had loosened after chitin removal may have adhered along their surfaces during the reaction at 85 °C, as some β-1,3-glucans, such as curdlan, form gels upon heating^15)^. This is consistent with the slightly larger ABF width in reishi after chitinase treatment, but the structure of the aggregates was not observed, and these interpretations remain speculative.

In this study, chitin and β-1,3-glucan could each be removed mainly from mushroom pulp fibers by chitinase and β-1,3-glucanase, respectively. This suggests that the composition of the pulp can be adjusted enzymatically, which may provide a means of purifying or modifying fungal chitin. In addition, chitinase activity is measured with crustacean-derived colloidal chitin, dye-labeled chitin, soluble synthetic substrates, and so on, but the scarcity of suitable substrates makes activity measurement difficult^16)^. Mushroom pulp contains fungal chitin in a near-native state together with β-glucan, and after chitinase treatment the suspension as a whole remained suspended. Furthermore, the extent of degradation can be followed with fluorescent probes and image analysis. Mushroom pulp may therefore also be useful for evaluating chitinases that act on fungal cell walls. However, we did not measure the absolute amount of chitin in the pulp, and the image quantification was performed for a single experiment. Combining these measurements with quantification of released sugars would allow a more definitive discussion.

## Acknowledgments

We thank Grow up farm (Minamiminowa, Nagano, Japan) for providing dried shiitake. This work was supported by the Konno & Restar Foundation through its FY2025 Research Grant for Young Researchers (No. 2025-02-005).

