## Supporting Information for "Contrasting morphological responses of mushroom pulp fibers to chitinase and β-1,3-glucanase"


**Contents**


S1. Image analysis procedure (Fig. S1, Table S1)

S2. Example of the processing of one field (Fig. S2)

S3. Brightness correction of fiber width (Fig. S3)

S4. Fields excluded from analysis (Fig. S4)

S5. Number of fields and segments analyzed (Table S2)

### S1. Image analysis procedure

All images were analyzed with the same settings in Python (NumPy, SciPy, scikit-image). The overall procedure is shown in Fig. S1, and the parameters and acceptance criteria are listed in Table S1. For each image, only the camera channel corresponding to the dye was used (CFW, blue; ABF, green; WGA, red). Images taken under transmitted light during imaging were identified automatically (the smallest of the medians of the R, G, and B channels > 40; transmitted-light images 51–100, fluorescence images 1–13) and excluded.

**Staining signal.** Each image was smoothed with a Gaussian filter ($\sigma = 2$ px), and a local background was estimated by grayscale opening with a disk of 40 µm diameter on an image downsampled by a factor of 8, followed by linear interpolation to the original size. The mean of (smoothed image − background) over the whole field was used as the staining signal of the field. For each group, the median over fields was divided by the median of the control, and 95% confidence intervals were obtained by resampling fields of the treatment and the control independently (5000 bootstrap replicates). The field-wide value was used instead of the intensity of detected fibers because fibers whose signal has dropped are not detected, so that measuring detected fibers only underestimates the decrease.

**Fiber centerline.** Instead of binarizing the image and skeletonizing it, which merges overlapping fibers into one object and produces spurious skeleton branches, the centerline was obtained directly as the intensity ridge with sub-pixel accuracy (Steger, 1998). The Hessian was evaluated at seven scales spaced geometrically over the expected width range, and for each pixel the scale with the largest scale-normalized response was selected. Ridge points were retained by hysteresis on the response (connected sets containing points in the top 20% were kept down to the 40th percentile).

**Width.** At every ridge point, the intensity profile was sampled perpendicular to the centerline at 0.5 px intervals, and its full width at half maximum (FWHM) was determined. Because overlapping or bundled fibers give wrong widths, each profile was accepted only when it met the criteria in Table S1, which are independent of the width itself. The median width was calculated for each branch (connected ridge) with at least five accepted points, then for each field, and then for each condition. Because the measurable width is the width of the visibly stained part, it depends on the brightness of the field; this dependence was corrected as described in S3. Width was not determined for conditions in which the staining signal was below one-third of the control.

**Kink and tortuosity.** Ridge pixels were thinned, short spurs (< 16 px) were pruned, and the skeleton was split at branch points into unbranched arcs. Arcs broken at crossings were reconnected when their end tangents were aligned (gap ≤ 12 px, angle ≤ 35°). Along each path, only continuous runs of points accepted for shape (Table S1) were used, with gaps of ≤ 2 µm filled. Runs were resampled at 0.5 µm intervals and smoothed (1.0 µm), and runs shorter than 20 µm were discarded. Kink was the change in chord direction per unit length evaluated over a 2.0 µm baseline (°/µm), and tortuosity was the ratio of arc length to straight-line distance over a 20 µm window. The median of each segment was used as one value, and the median per field was used for testing. Kink and tortuosity were evaluated in CFW images only, in which sufficiently long continuous segments could be obtained.

**Statistics.** Each treatment was compared with the control of the same species and probe by a two-sided Mann–Whitney U test with the field as one sample, and $p$ values were adjusted by Holm’s method within each species × probe. Because one reaction tube was quantified for each condition, the intervals and tests describe differences relative to the field-to-field variation within one sample.

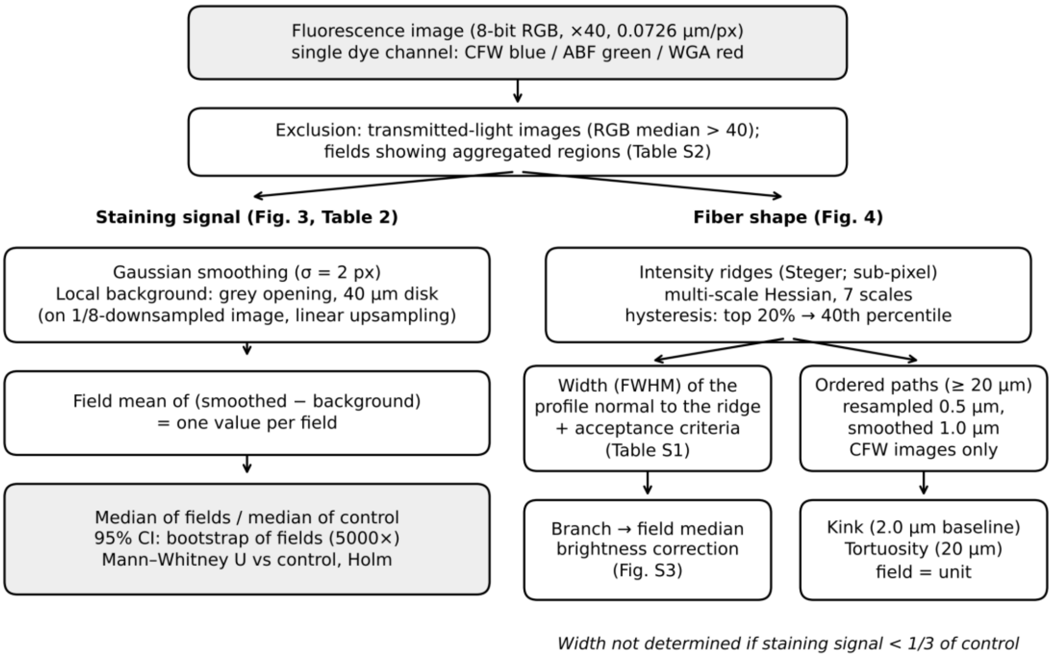


**Fig. S1** Image analysis workflow. Left, staining signal (Fig. 3 and Table 2 of the main text); right, fiber shape (Fig. 4 of the main text).

**Table S1 Parameters and acceptance criteria**

| Step | Parameter or criterion | Value |
| --- | --- | --- |
| All | Pixel size (×40 objective) | 0.0726 µm/px (13.770 px/µm) |
| All | Transmitted-light image | smallest RGB channel median > 40 |
| Staining signal | Gaussian smoothing | $\sigma = 2$ px |
| Staining signal | Local background | grayscale opening, 40 µm disk (1/8-downsampled image) |
| Ridge detection | Pre-smoothing | $\sigma = 0.11$ µm |
| Ridge detection | Expected width range | 0.8–15 µm (Shiitake), 0.8–10 µm (Reishi) |
| Ridge detection | Hessian scales | 7, geometric; scale-normalization $\gamma = 0.5$ |
| Ridge detection | Hysteresis on ridge response | top 20%, extended down to the 40th percentile |
| Ridge | Region of interest | Triangle threshold, dilated |

| Step | Parameter or criterion | Value |
| --- | --- | --- |
| detection | | |
| Width (FWHM) | Contrast (peak − background) | ≥ per-image threshold (Otsu) |
| Width (FWHM) | Left–right asymmetry of half-maximum points | ≤ 0.35 |
| Width (FWHM) | Background imbalance (difference / contrast) | ≤ 0.5 |
| Width (FWHM) | Shoulder (non-monotonic decrease) | none |
| Width (FWHM) | Number of distinct peaks in the profile | 1 |
| Width (FWHM) | Distance to the neighboring ridge | > own width |
| Width (FWHM) | Crowding (raised baseline on both sides) | ≤ 0.45 |
| Width (FWHM) | Points per branch | ≥ 5 |
| Shape | Points accepted for shape | contrast, single peak, and neighbor distance criteria above |
| Shape | Spur pruning; arc linking | < 16 px; gap ≤ 12 px, angle ≤ 35° |
| Shape | Gap filling; resampling; smoothing | 2 µm; 0.5 µm; 1.0 µm |
| Shape | Minimum segment length | 20 µm |
| Shape | Kink baseline; tortuosity window | 2.0 µm; 20 µm |
| Width, all | Not determined | staining signal < 1/3 of control |
| Statistics | Bootstrap replicates; random seed | 5000 (signal), 4000 (width, shape); 20260906 |

### S2. Example of the processing of one field

Fig. S2 shows the processing of one CFW image of the reishi control. The same settings were applied to all images.

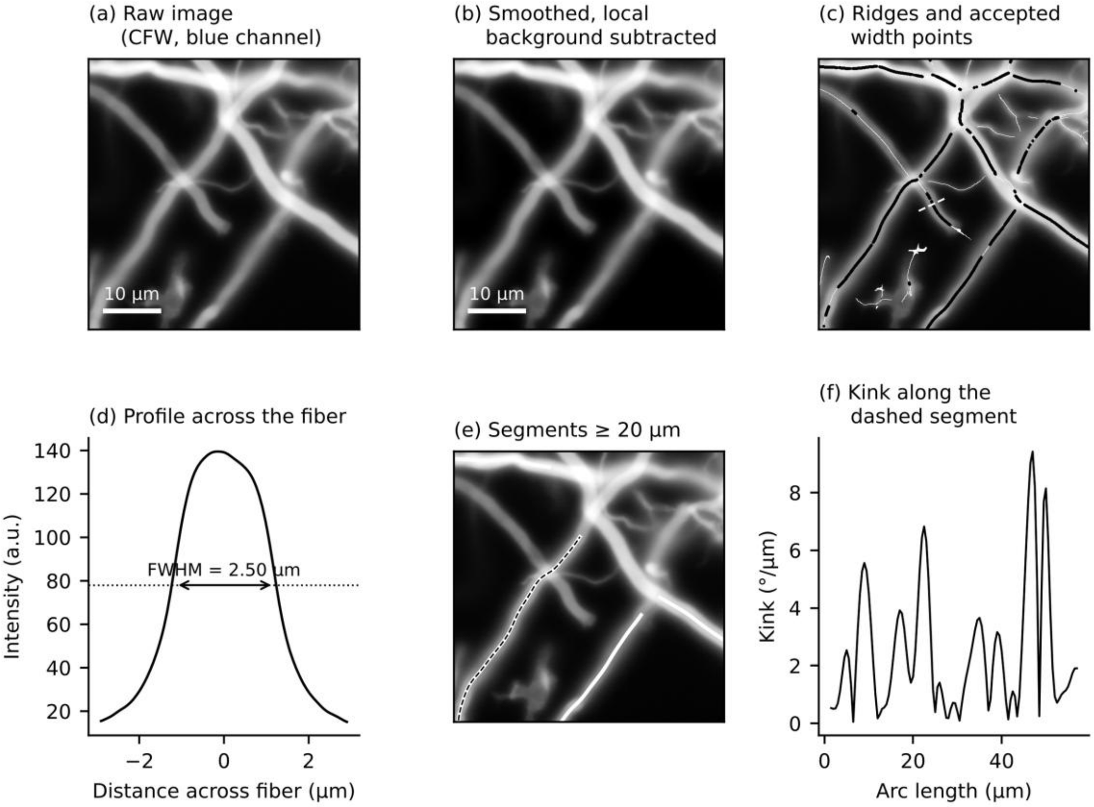


**Fig. S2** Processing of one field (reishi, control, CFW; a 700 × 700 px region of a 3840 × 2160 px image). (a) Blue channel of the raw image. (b) After Gaussian smoothing and subtraction of the local background; the mean of this image over the whole field is the staining signal of the field. (c) Detected intensity ridges (white) and ridge points whose width profile met all acceptance criteria (black). The white dashed line marks the profile shown in (d). (d) Intensity profile perpendicular to the ridge and its full width at half maximum. (e) Continuous segments of at least 20 µm used for kink and tortuosity (white); the dashed line marks the segment shown in (f). (f) Kink along the segment marked in (e). Scale bars: 10 µm.

### S3. Brightness correction of fiber width

Because the FWHM is the width of the part that is visibly stained, darker fields give smaller widths. For each species × probe, the log of the field median width was regressed on the log of the field staining signal after centering both within each condition, so that the treatment effect itself was not absorbed into the slope (Fig. S3). Using the slope $b$, every field was corrected to the median brightness of the control: $\log w_{\text{adj}} = \log w - b\,(\log I - \log I_{\text{control}})$, where $w$ is the field median width and $I$ is the field staining signal. The slopes were 0.09–0.16, i.e., a twofold difference in brightness changes the width by about 6–11%.

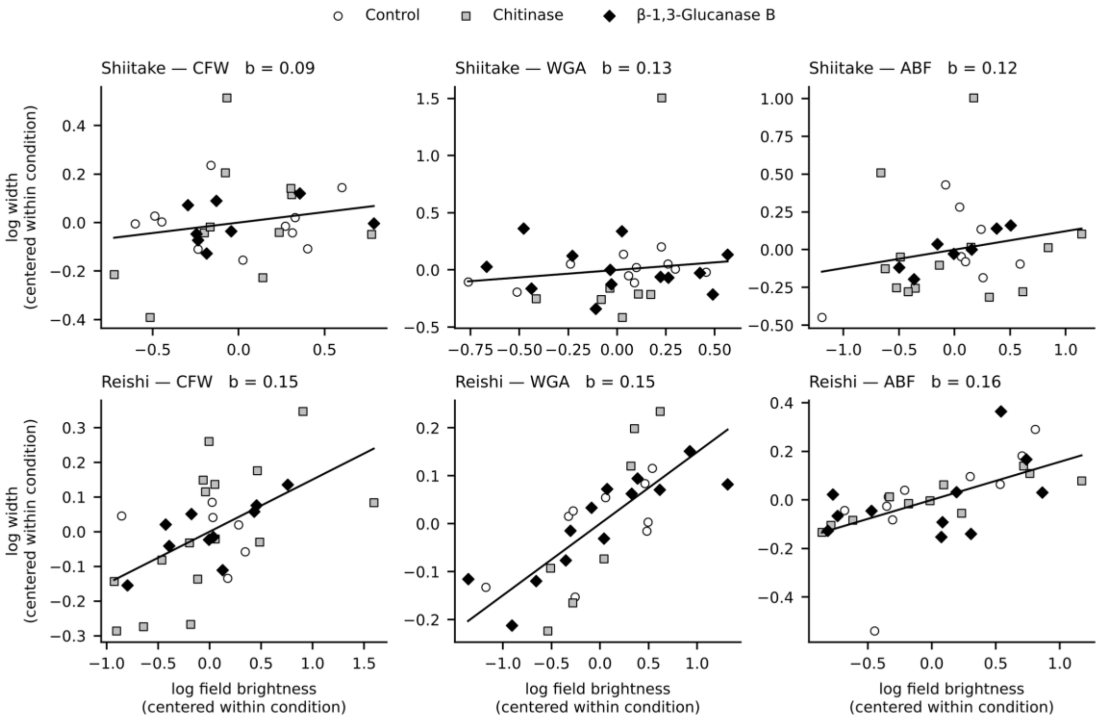


**Fig. S3** Relationship between field brightness and fiber width within conditions. Each point is one field; both axes are natural logarithms centered within each condition. The line shows the pooled slope $b$ used for the correction.

### S4. Fields excluded from analysis

During imaging of the shiitake chitinase sample stained with ABF, six fields showing aggregated regions were recorded (one example in Fig. S4). In these regions, the fibers retained their tubular shape but were densely packed into mats or sheets, so that the amount of sample in the field was much larger than in other fields and individual fibers could not be measured. These fields were excluded from all analyses. Including them raised the ratio of the ABF signal for this condition from 0.59 (95% CI 0.37–1.00) to 0.92 (0.46–1.67), and the six fields alone gave 2.12.

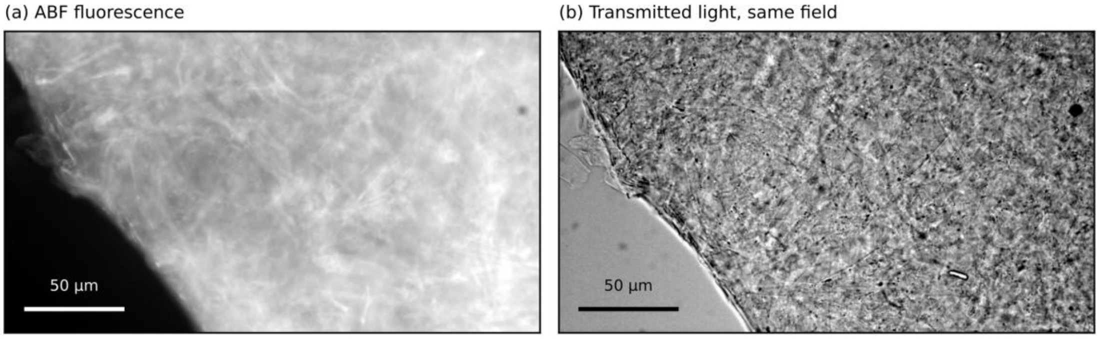


**Fig. S4** Example of an excluded field (shiitake, chitinase, ABF). (a) Fluorescence image (green channel). (b) Transmitted-light image of the same field. The fibers are densely packed into a sheet with a sharp edge. Scale bars: 50 µm.

### S5. Number of fields and segments analyzed

**Table S2 Number of fields and segments analyzed**

| Species | Probe | Control | Chitinase | β-1,3-Glucanase |
| --- | --- | --- | --- | --- |
| Shiitake | CFW | 11 / 11 / 75 | 11 / n.d. / 5 | 8 / 8 / 60 |
| Shiitake | WGA | 11 / 11 / — | 7 / n.d. / — | 13 / 13 / — |
| Shiitake | ABF | 8 / 8 / — | 13 / 13 / — | 7 / 7 / — |
| Reishi | CFW | 6 / 6 / 96 | 16 / n.d. / 108 | 10 / 10 / 134 |
| Reishi | WGA | 9 / 9 / — | 7 / n.d. / — | 13 / 13 / — |
| Reishi | ABF | 10 / 10 / — | 12 / 12 / — | 13 / 11 / — |

Values are: fields used for the staining signal / fields with at least one branch for width / segments (≥ 20 μm) for kink and tortuosity (CFW only). In total, 185 fluorescence images were analyzed. Width was not determined for conditions in which the staining signal was below one-third of the control (chitinase for CFW and WGA in both species), and kink and tortuosity of the chitinase condition are reference values.
